# SPICE: A Contrastive Embedding Framework for Patch-Wise Segmentation of Growth Plate Histology

**DOI:** 10.64898/2026.12.06.771734

**Authors:** Yeonsoo Chung, Kevin Chen, Seung-Hyun Hong, Peter F. Maye, David W. Rowe, Dong-Guk Shin

**Affiliations:** School of Computing, University of Connecticut, Storrs, CT, USA; Department of Computer Science, Brown University, Providence, RI, USA; School of Dental Medicine, UConn Health, Farmington, CT, USA

**Keywords:** Growth plate analysis, Contrastive embedding, Patch-based segmentation, Weakly supervised learning, Computational pathology

## Abstract

Accurate analysis of knee growth plate architecture is essential for understanding skeletal development and disorders such as osteoarthritis. However, most existing histological segmentation pipelines depend on dense pixel-level annotations and manual threshold tuning, limiting scalability and robustness under image staining variability. In this work, we present SPICE, a patch-wise segmentation framework that learns a contrastive embedding space from representative tissue regions and classifies patches using a lightweight classifier. The guiding tenet of SPICE is to construct a structured latent space by promoting intra-class compactness and inter-class separation, thus minimizing reliance on exhaustive ground truth masks. We also introduce an RGB-based embedding method that adapts to staining differences without the need for manual thresholding. Our method enhances region-of-interest (ROI) extraction, and enables localized, interpretable classification of germinal, proliferative, and hypertrophic zones. Computational experiments on growth plate segmentation show that SPICE achieves an patch-level accuracy of 0.80, outperforming a standard CNN baseline (accuracy = 0.69). Advantages of SPICE include reducing patch annotation requirements and thus lowering computational cost, while providing a flexible, interpretable, and domain-adaptive solution for automated growth plate segmentation. Our method should also be usable in broader skeletal tissue analyses.

## I. Introduction

Histological examination of the growth plate provides a crucial window into the cellular dynamics underlying skeletal development and disease progression. The growth plate or epiphyseal plate, is responsible for longitudinal bone growth through endochondral ossification, where proliferative chondrocytes align into columns and later hypertrophy before being replaced by bone tissue [1], [2]. Identifying morphological zones—germinal, proliferative, and hypertrophic—in histological sections is vital for assessing growth plate dynamics and detecting pathological changes. However, this task remains labor-intensive and subjective, requiring expert annotation of complex tissue regions.

Although deep learning-based image segmentation methods, such as U-Net [3], have shown strong performance across many biomedical applications [4], they rely heavily on large, pixel-level annotated datasets, which are costly and time-consuming to obtain [5], [6]. Moreover, these models frequently suffer from domain shift—variations in staining, resolution, or imaging artifacts—which drastically degrade their generalizability across histological datasets [7]. For example, a model trained on eosin-stained images may perform poorly on hematoxylin-rich samples, requiring additional tuning or retraining.

Classical image processing techniques—such as thresholding and morphological operations—have long been applied in biomedical imaging, particularly on grayscale data. However, these methods typically require extensive per-image tuning and lack robustness when applied across samples with heterogeneous staining or imaging conditions. Such limitations present a major barrier to scalable and reproducible analysis in digital pathology workflows.

Recent advances in contrastive learning have demonstrated that structuring feature representations through similarity-based objectives can significantly improve the quality and interpretability of trained embeddings without requiring dense supervision [8]. Building on this insight, we introduce SPICE (Scalable Patch-wise Image Contrastive Embedding)—a lightweight and interpretable patch-wise segmentation framework designed for histological images. By constructing a discriminative latent space using contrastive loss, SPICE enables robust classification of morphologically distinct tissue zones while minimizing annotation effort. Our approach is motivated by the following core principles:

1. Label-efficient contrastive embedding: Using contrastive learning, we train a compact embedding space from a few reference patches per growth plate region of interest (ROI), optimizing intra-class compactness and inter-class separation.
2. Stain-adaptive RGB embedding: We introduce an RGB vector embedding method to identify growth plate areas, allowing flexible region extraction across samples without manual thresholding.
3. Efficient CPU-level inference: The entire pipeline operates with low computational demand, making it suitable for deployment in research and clinical settings with limited computing power.

Our framework is trained on a single image, making it resilient to domain variability while enabling localized segmentation across the entire tissue section. As illustrated in Figure 1, columnar chondrocytes in the proliferative zone exhibit vertically aligned morphology with darker nuclei, while hypertrophic cells appear swollen with lighter cytoplasm. These morphological cues guide our contrastive embedding space, where spatially overlapping patches are classified using a lightweight neural classifier. Quantitative evaluation shows that SPICE achieves an accuracy of 0.8, outperforming standard CNN baselines trained with binary cross-entropy.

**Fig. 1:**
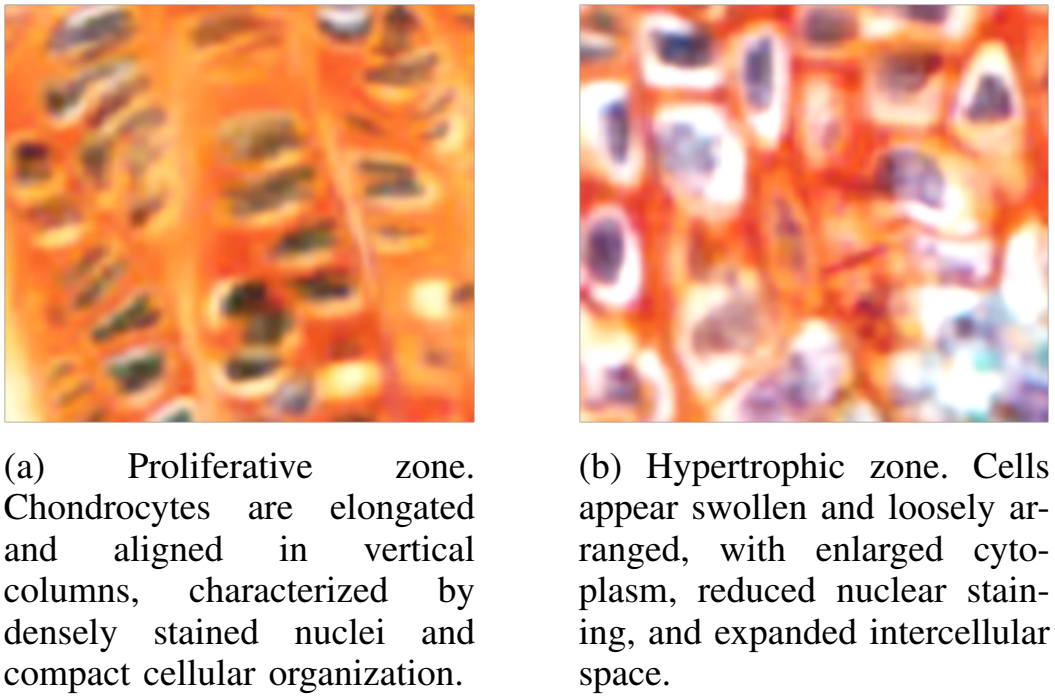
Representative examples of proliferative (columnar area) and hypertrophic zones, illustrating distinct morphological characteristics. Both regions were extracted from the same histological sample to highlight intra-sample variation within the growth plate.

**Fig. 2:**
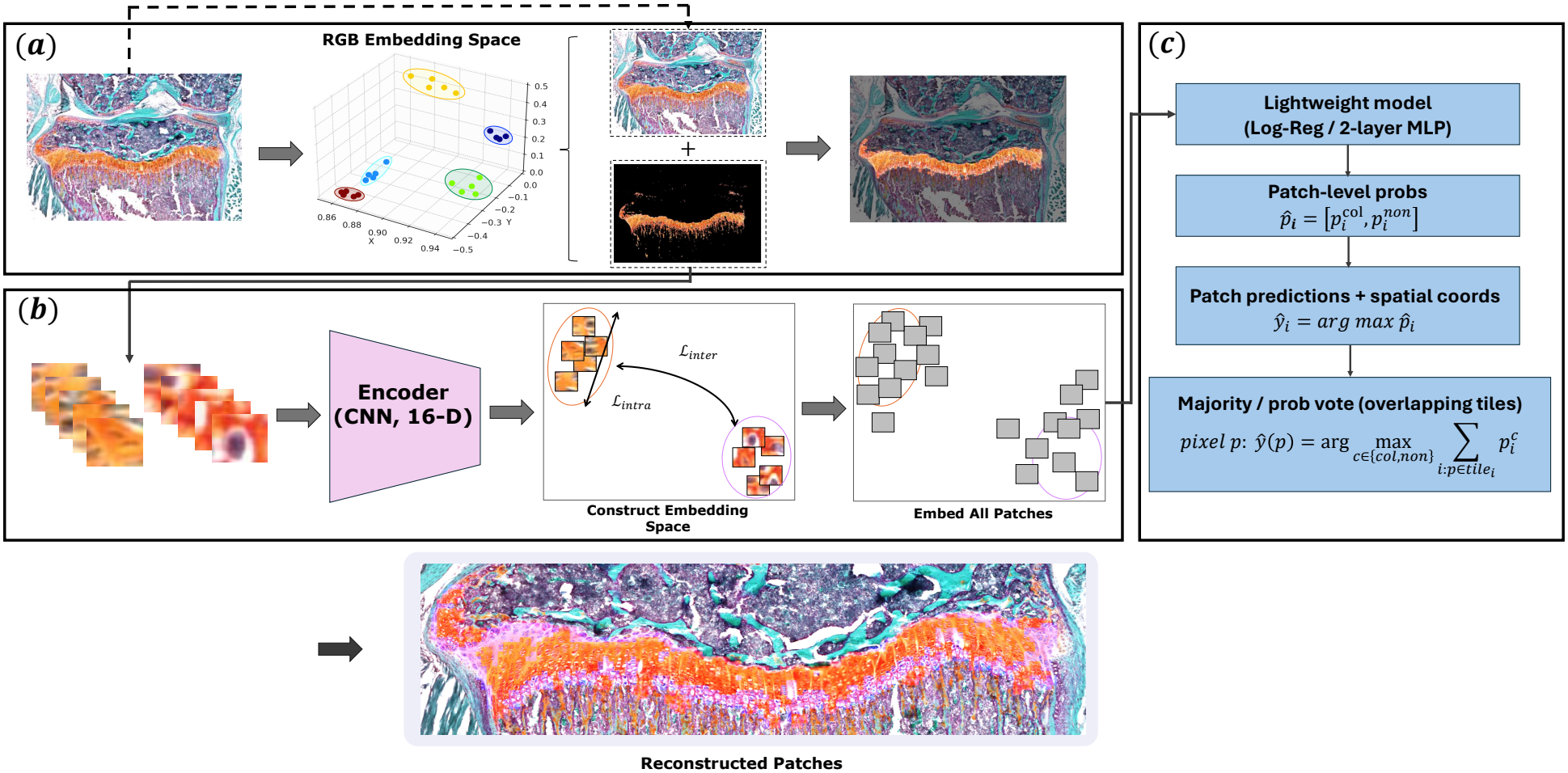
Workflow for Patch-Wise Detection of Knee Growth Plate Zones: (a) The growth plate region (highlighted in brown) is extracted using an RGB embedding-based similarity method, which offers greater robustness to staining variability than traditional thresholding techniques; (b) Reference regions with distinct morphological characteristics are selected, and 64 × 64 image patches are randomly extracted. These patches are used to train a contrastive embedding space, guided by intra-class compactness loss ℒ_intra_ and inter-class separation loss ℒ_inter_. The embedding is optimized by pulling samples toward their respective class centers and pushing different class centers apart. All patches from the full growth plate are then projected into this learned latent space; (c) A lightweight classifier (e.g., logistic regression) is applied to assign binary labels—columnar or non-columnar—to the embedded patches. The final segmentation map is reconstructed by aggregating the predictions at the 32 × 32 patch level, yielding a spatially resolved delineation of the columnar zone.

**Fig. 3:**
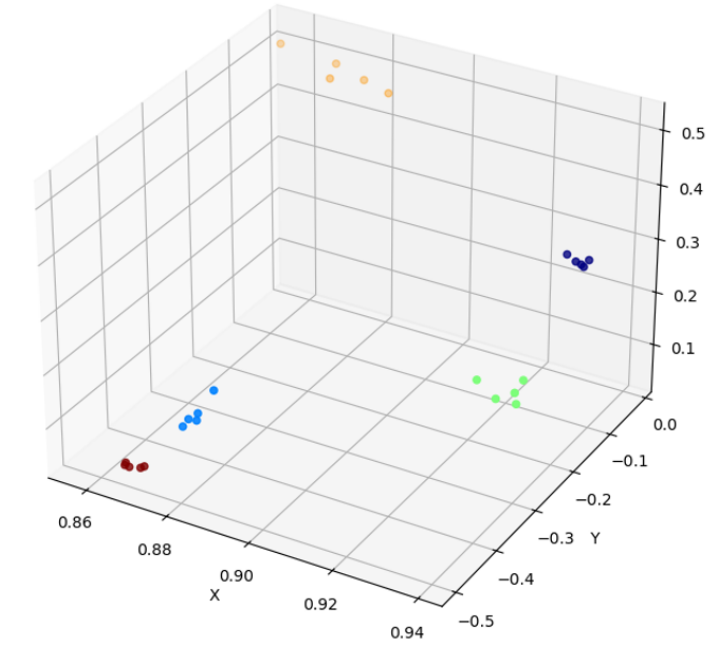
Visualization of five representative RGB color groups used to construct the embedding space. The number of groups can be adjusted depending on the task. For growth plate detection, the brown group serves as the primary reference.

By minimizing reliance on manual annotations and reducing computational burden, SPICE presents a scalable and domain-adaptive solution for growth plate segmentation. While this study focuses on skeletal tissues, the approach may be extended to other histological imaging contexts where region-specific tissue structures are present.

## II. Related Work

### A. Computational Histology and Patch-Based Representation Learning

While deep learning models such as U-Net have achieved strong performance in biomedical segmentation tasks, they require extensive pixel-level annotations and may struggle with domain shift. Patch-based processing has emerged as a scalable alternative, especially in the context of whole-slide images (WSIs), which are too large for end-to-end CNNs.

To overcome annotation scarcity, weakly supervised methods such as CLAM [9] demonstrate effectiveness by aggregating patch-level features with attention mechanisms for slide-level classification. These approaches leverage multiple instance learning (MIL) to detect disease-relevant regions without dense supervision. Building on this foundation, embedding-based techniques have been adopted to capture morphological subtleties and provide interpretable feature spaces.

Contrastive learning has proven especially valuable in this context. Early methods such as contrastive loss [10] and triplet loss [11] encourage separation of classes in latent space. More recent works such as Proxy-NCA [12] and supervised contrastive learning [13] improve convergence and performance in low-label settings. In histopathology, self-supervised and contrastive pretraining methods [14], [15] have enabled representation learning for tissue morphology, showing gains in clustering, retrieval, and classification. Our approach builds on these ideas to learn patch-level embeddings that separate chondrocyte zones in a label-efficient and interpretable manner.

### B. Growth Plate and Skeletal Tissue Analytics

Computational methods for analyzing growth plate architecture remain underdeveloped, despite its critical role in endochondral ossification and long-term skeletal health. While most osteoarthritis (OA) studies focus on articular cartilage degradation and subchondral bone remodeling, relatively few tools have been designed to assess spatially organized zones within the epiphyseal growth plate—particularly the columnar structure of proliferative chondrocytes.

Recent work by Yang et al. [16] demonstrated the use of deep learning models to identify chondrocytes from histological images of arthritic cartilage. While effective, such approaches rely heavily on pixel-level annotations and require consistent staining quality, making them difficult to scale for large or heterogeneous datasets. These limitations are especially problematic in growth plate analysis, where subtle morphological transitions across germinal, proliferative, and hypertrophic zones are challenging to annotate consistently and are highly sensitive to staining variation.

The lack of scalable tools that can quantify columnar organization and spatial transitions in the growth plate limits our ability to systematically investigate OA-related developmental abnormalities. This gap motivates the development of automated, label-efficient pipelines that can robustly segment skeletal tissue zones with minimal supervision. Particularly, there is no method that can currently address label-efficient segmentation of growth plate zones (Fig. 1a). We tackle this growth plate zone segmentation problem with a contrastive embedding framework described next.

Despite these advances, no method currently addresses label-efficient segmentation of growth plate zones (Fig. 1a). We tackle this gap with a contrastive embedding framework described next.

## III. Methodology

### A. Growth Plate Region Selection

Identifying the growth plate region is a critical preprocessing step for downstream analysis. Traditional approaches often rely on RGB thresholding to isolate the ROI. However, due to variability in staining conditions across WSIs, such methods can capture unintended insufficient areas and require extensive manual adjustment.

To address this limitation, we propose an embedding-based approach for growth plate extraction. Instead of relying on fixed RGB thresholds, we construct an RGB embedding space from a set of manually selected representative pixel values corresponding to the growth plate region. Each pixel in the image is then mapped to this embedding space, and cosine similarity is computed between the pixel vectors and the representative vectors.

Pixels with high cosine similarity to the reference growth plate embeddings are retained, enabling flexible and adaptive region selection across varying staining conditions. This similarity-based filtering approach reduces reliance on manual adjustment and enables consistent region extraction across samples with varying staining conditions. The resulting binary mask defines the growth plate ROI, from which all analysis patches are subsequently extracted.

### B. Embedding space construction

To enable localized patch-wise analysis, we first identify representative anatomical regions from high-resolution histological images of mouse growth plates. Reference regions are manually selected to include both columnar and non-columnar tissue zones. Columnar regions, corresponding to the proliferative zone, are chosen based on the aligned, vertical arrangement of proliferative chondrocytes. Non-columnar regions—including germinal and hypertrophic zones—are selected for their lack of columnar structure. Multiple examples can be selected from different areas of the columnar and non-columnar zones to capture intra-zone morphological variation.

From each labeled reference region, we extract multiple 64 × 64 sized patches using random sampling. To ensure that sampled patches contain meaningful tissue information, we apply an intensity threshold filter, discarding patches dominated by background pixels. For segmentation inference across full tissue sections, we extract overlap patches in a sliding-window manner, using a stride of 32 pixels. This design allows us to later perform aggregation at the mini-patch (32 × 32) level for smoother and clearer boundary estimation.

### C. Contrastive Embedding for Patch-Level Representation

To distinguish morphologically distinct zones in the growth plate without requiring dense manual annotations, we leverage contrastive learning to construct a semantically structured embedding space. This approach encourages patches from the same anatomical class to cluster together, while pushing apart patches from different classes—allowing interpretable and efficient downstream classification.

We design a fully connected patch embedding model *f* (·) that maps each 64 × 64 RGB patch *x*_*i*_ to a *d*-dimensional unit vector in a latent space:

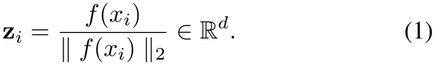

Unlike traditional segmentation models that require pixel-level masks, our approach relies on weak supervision using representative image regions. Patches extracted from manually selected columnar and non-columnar zones are used to train the model. These labeled patches guide the embedding model via a contrastive learning objective that encourages both intra-class compactness and inter-class separation.

Let **c**_*k*_ ∈ ℝ^*d*^ denote the centroid (prototype) of class *k* ∈ {0, 1}, representing the non-columnar and columnar classes, respectively. The overall loss function is defined as:

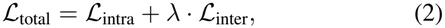

where *λ* is a hyperparameter that controls the trade-off between intra-class and inter-class objectives.

#### 1) Intra-Class Compactness Loss

The intra-class loss ℒ _intra_ encourages each patch embedding **z**_*i*_ to align with its class centroid 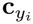. It is formulated using cosine distance:

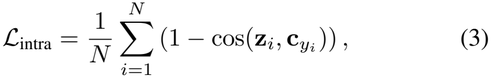

where *N* is the number of training patches and *y*_*i*_ ∈ {0, 1} is the label of patch *i*. Minimizing this term ensures embeddings of the same class cluster tightly around their respective centroid.

#### 2) Inter-Class Separation Loss

The inter-class loss ℒ _inter_ promotes clear distinction between class prototypes in both angular direction and spatial distance. It is defined as:

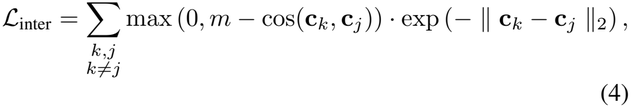

where *m* is a margin hyperparameter that enforces angular dissimilarity between centroids **c**_*k*_ and **c**_*j*_. This loss has two key components:

- Cosine margin term:

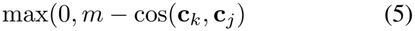

penalizes insufficient angular separation. If the cosine similarity is above the margin *m*, no penalty is applied. Otherwise, the closer the two centroids are directionally, the greater the penalty.
- Exponential weighting term:

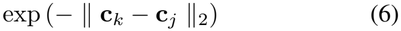

amplifies the penalty when centroids are close in Euclidean distance. When centroids are already far apart, this term decays, reducing unnecessary influence on well-separated pairs.

Together, these components promote a discriminative and interpretable embedding space, where class prototypes are directionally orthogonal and spatially dispersed. This structured latent space improves downstream classification by enabling simple linear classifiers to operate effectively with minimal supervision.

### D. Embedding-Based Patch Classification and Reconstruction

Following the construction of the embedding space, we project unseen patches extracted from the full growth plate image into the learned latent space. A lightweight classifier (e.g., logistic regression) was then trained on the embedded representations to perform binary classification of patches as either columnar or non-columnar. This classifier operates in the 10-dimensional embedding space and outputs a soft probability score for each patch, indicating its likelihood of belonging to the columnar zone.

When a sigmoid activation is used in the final layer, the classifier produces continuous outputs in the range [0, 1], enabling flexible thresholding or probabilistic interpretation.

These predictions were then spatially reassembled by projecting each classified patch back to its original position within the image.

To enhance spatial resolution and reduce blocky artifacts, each 64 × 64 patch is subdivided into four overlapping 32 × 32 sized mini-patches, and the predicted scores were distributed accordingly. A post-processing step is applied to refine the segmentation: regions classified as columnar were first isolated and morphologically smoothed using hole-filling and connectivity constraints. The remaining areas are then assigned to the germinal and hypertrophic zones based on proximity to the image’s top and bottom edges, respectively, completing the anatomical segmentation of the growth plate.

### e. Hyperparameter Settings

Our framework involves several key hyperparameters that control region selection, patch embedding, and spatial inference. Below, we outline the main parameters and their roles in the pipeline:

#### 1) RGB Vectors for Growth Plate Detection

To extract the growth plate region, we define a set of representative RGB vectors that correspond to the brown-stained cartilage area. These vectors form the basis for color-space clustering used in ROI extraction. The number and values of these reference vectors can be adjusted depending on staining variation across datasets.

#### 2) Patch Size and Stride

To capture localized histological features, each input image is divided into fixed-size spatial patches. The patch size determines the granularity of morphological context, while the stride controls the density of patch sampling. A larger patch size captures broader structures but may blur local details, whereas a smaller stride increases spatial resolution at the cost of computational overhead.

In our experiments, we used 64 × 64 pixel patches with a stride of 32 pixels. This setting achieves a balance between contextual coverage and resolution. For final reconstruction, predictions are aggregated and mapped onto 32 × 32 pixel regions to produce a finely resolved segmentation map.

#### 3) Number of Patches for Embedding Training

To construct a meaningful embedding space, we randomly select a fixed number of patches (e.g., 200–400) from user-defined regions for each class. This sampling is designed to be representative of the local tissue phenotype.

#### 4) Latent Space Dimensionality

The patch embedding model projects each input patch into a low-dimensional latent space, typically with 10 dimensions. This allows compact yet discriminative representation suitable for downstream classification and visualization.

#### 5) Contrastive Loss Balancing Parameter λ

The contrastive learning objective in our framework combines two complementary terms: intra-class compactness ℒintra, which encourages embeddings within the same class to cluster tightly, and inter-class separation ℒinter, which promotes distinctiveness between different class centroids. These terms are balanced using a weighting parameter *λ*, with the total loss formulated as:

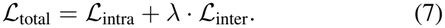

A higher value of *λ* places greater emphasis on maximizing inter-class separation, potentially enhancing class discriminability at the cost of intra-class compactness. Conversely, lower values prioritize pulling samples closer to their respective class centers. In our experiments, we empirically set *λ* = 1.0 to achieve a balanced trade-off between class separation and compact embedding clusters.

These hyperparameters were empirically tuned for robust performance across varied histological conditions, and the framework allows easy adjustment depending on the dataset or resolution.

## IV. Results

### A. RGB Embedding Space for Growth Plate Extraction

To enable robust growth plate detection across variable staining conditions, we constructed an RGB embedding space from selected representative color vectors. These vectors are grouped into clusters, each representing a distinct color category. For growth plate extraction, the cluster corresponding to brown tones is used as the reference to isolate the ROI.

To evaluate the effectiveness of our growth plate region selection method, we compared traditional RGB thresholding against our SPICE. As shown in Figure 4(a), manual thresholding often fails to identify the full extent of the growth plate due to variability in staining intensity, especially in lighter brown areas. This leads to incomplete or inconsistent ROI extraction across samples. In contrast, SPICE leverages cosine similarity within a learned RGB feature space to detect the entire growth plate region, including subtle color gradients (Figure 4(b)). This approach eliminates the need for per-image tuning and enhances robustness to staining variability, enabling more consistent and accurate downstream patch extraction.

**Fig. 4:**
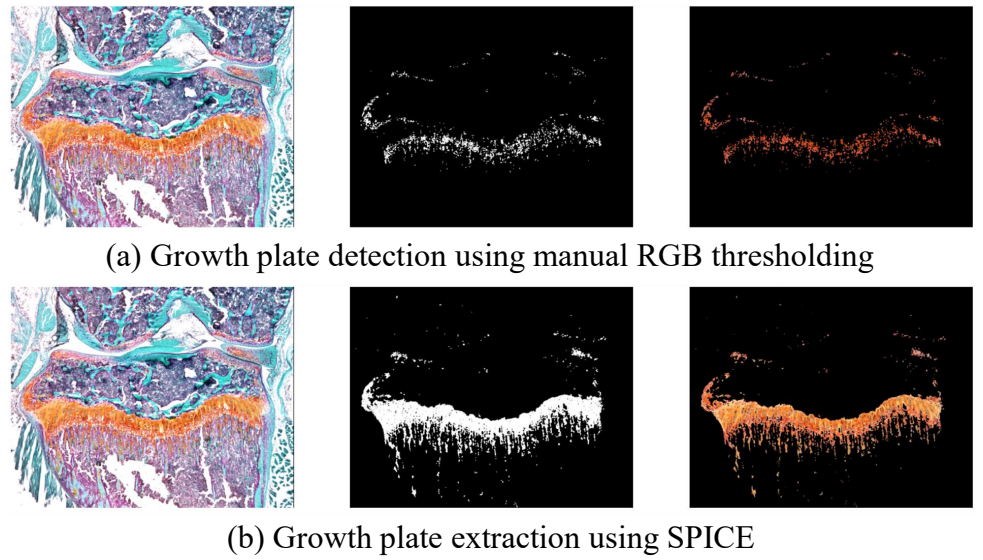
Comparison of growth plate region detection methods. (a) Manual RGB thresholding fails to capture the full extent of the growth plate, particularly lighter-stained regions, resulting in incomplete coverage. (b) SPICE captures the full anatomical region, including subtle staining variations, providing improved accuracy and robustness without manual tuning.

### B. Patch-Level Validation and Comparison with Baseline

Given the patch-based design of our framework, we evaluated classification performance using patch-level metrics rather than traditional pixel-wise scores such as IoU or Dice. For each patch, a ground truth label was assigned according to the centroid’s location within manually annotated reference zones (germinal, proliferative/columnar, or hypertrophic). Model predictions were compared against these anatomical labels to calculate accuracy, precision, recall, and F1-score.

To validate the effectiveness of the SPICE framework, we quantitatively compared it with a conventional CNN-based patch classifier. Both models were trained on the same set of annotated patches and evaluated on a held-out set of 1,136 unseen patches, sampled from non-overlapping regions spanning all biologically relevant zones of the growth plate.

SPICE applies a lightweight logistic regression classifier to contrastive embeddings, enabling interpretable and efficient classification. In contrast, the CNN baseline directly processes raw 64 × 64 patches using a deeper network with batch normalization and dropout. Unlike SPICE, which leverages a structured embedding space, the CNN operates on pixel-level features without explicit spatial organization.

As summarized in Table I, SPICE achieved an overall accuracy of 80% versus 69% for the CNN. Notably, SPICE delivered substantial gains in proliferative zone recall (0.87 vs. 0.53) and germinal zone precision (0.91 vs. 0.69), indicating improved sensitivity and specificity in morphologically distinct regions. These improvements translated into higher F1-scores across all zones, reflecting the advantage of contrastive embeddings in capturing subtle biological differences between chondrocyte populations.

**TABLE I:** Patch-level classification performance of the CNN baseline and the proposed SPICE framework. Metrics are reported per anatomical zone: germinal, proliferative (columnar), and hypertrophic. SPICE outperforms the CNN in F1-score and overall accuracy, with marked improvements in proliferative zone recall and germinal zone precision.

| Model | Zones | Precision | Recall | F1 score | Accuracy |
|---|---|---|---|---|---|
| CNN | Germinal | 0.69 | 0.76 | 0.73 | 0.69 |
|  | Proliferative | 0.88 | 0.53 | 0.66 |  |
|  | Hypertrophic | 0.60 | 0.94 | 0.73 |  |
| **SPICE** | Germinal | 0.91 | 0.71 | **0.80** | **0.80** |
|  | Proliferative | 0.77 | 0.87 | **0.82** |  |
|  | Hypertrophic | 0.81 | 0.75 | **0.77** |  |

**TABLE II:** Effect of Embedding Dimension on Patch Classification Performance (Validation Set)

| **Dim** | **Accuracy** | **Precision** | **Recall** | **F1-score** |
|---|---|---|---|---|
| 5 | 17% | 0.17 | 0.17 | 0.34 |
| **10** | **80.1%** | **0.8** | **0.8** | **0.80** |
| 20 | 80% | 0.80 | 0.80 | 0.78 |
| 30 | 68% | 0.68 | 0.68 | 0.68 |

Figure 5 provides a visual comparison of zone-level classification results for both the SPICE framework and the CNN baseline. Figure 5(a) displays the ground truth annotations for germinal, columnar, and hypertrophic zones. Figure 5(b) illustrates the SPICE predictions, which closely match the anatomical reference and demonstrate balanced classification across all regions, with improved delineation of the columnar zone (highlighted by the yellow dotted box). In contrast, Figure 5(c) shows the CNN baseline predictions, which achieve high precision in the columnar zone but exhibit low recall and decreased performance in hypertrophic regions. These visual results, together with the quantitative findings, underscore the superior accuracy, balance, and interpretability of SPICE for patch-level tissue classification.

**Fig. 5:**
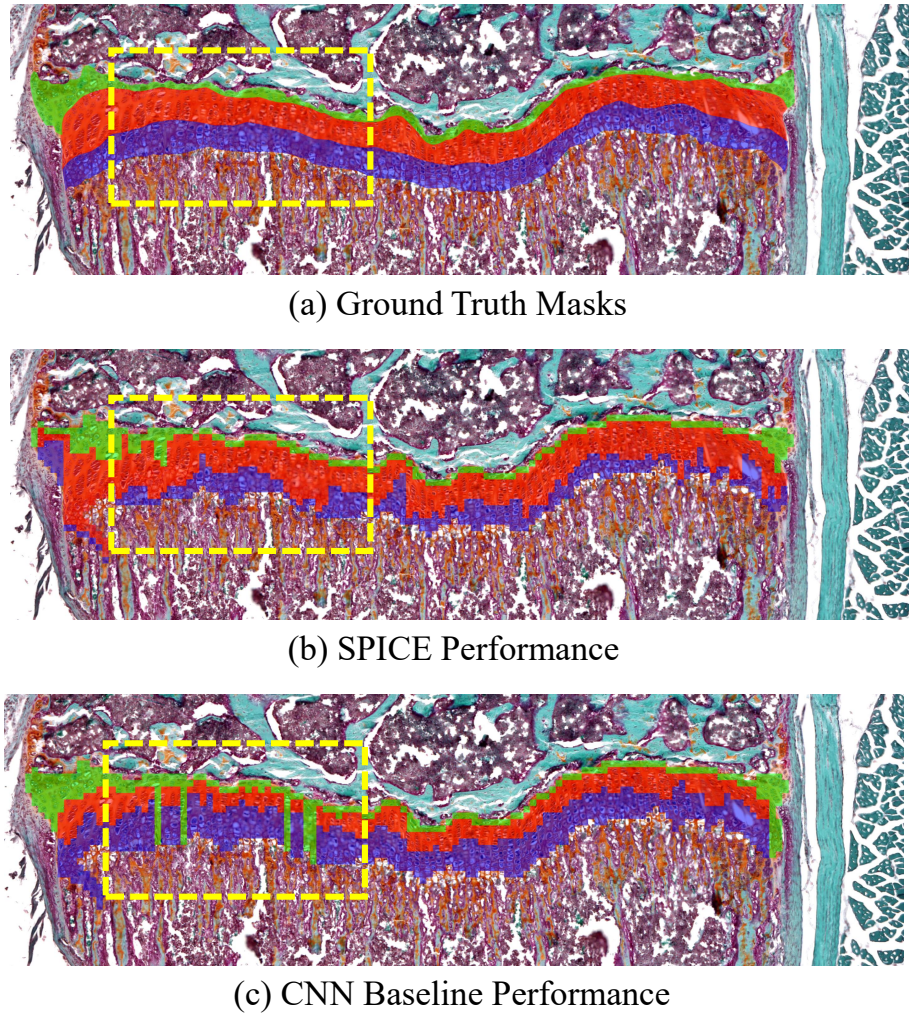
Zone-level segmentation performance comparison. (a) Ground truth annotations for germinal, columnar, and hypertrophic zones. (b) SPICE predictions, showing balanced classification with an overall accuracy of 80% and F1-scores of 0.80 (germinal), 0.82 (columnar), and 0.77 (hypertrophic). The yellow dotted box highlights improved delineation of the columnar region by SPICE compared to the CNN. (c) CNN baseline predictions, which attain high precision for the columnar zone (0.88) but low recall (0.53) and reduced precision in hypertrophic regions (0.60), with overall accuracy of 69%. Images were trimmed by 10% at the edges for evaluation.

Overall, these results highlight the benefits of embedding-based approaches for spatially informed and interpretable classification in structured tissues. SPICE demonstrated consistently robust performance across all anatomical zones, outperforming the CNN baseline in accuracy, balance, and generalization. This suggests that embedding-guided models are particularly well-suited for morphologically complex tissue analysis tasks such as growth plate segmentation.

## V. Ablation Study

### A. Effect of Embedding Loss Function: BCE vs. Contrastive

We evaluated how the choice of embedding loss function influences the structure and interpretability of the learned feature space. When trained with binary cross-entropy (BCE) loss, the patch embeddings are scattered and show poor separation between columnar and hypertrophic zones (Figure 6a). This scattered distribution makes it challenging to interpret or utilize the embeddings for downstream segmentation.

**Fig. 6:**
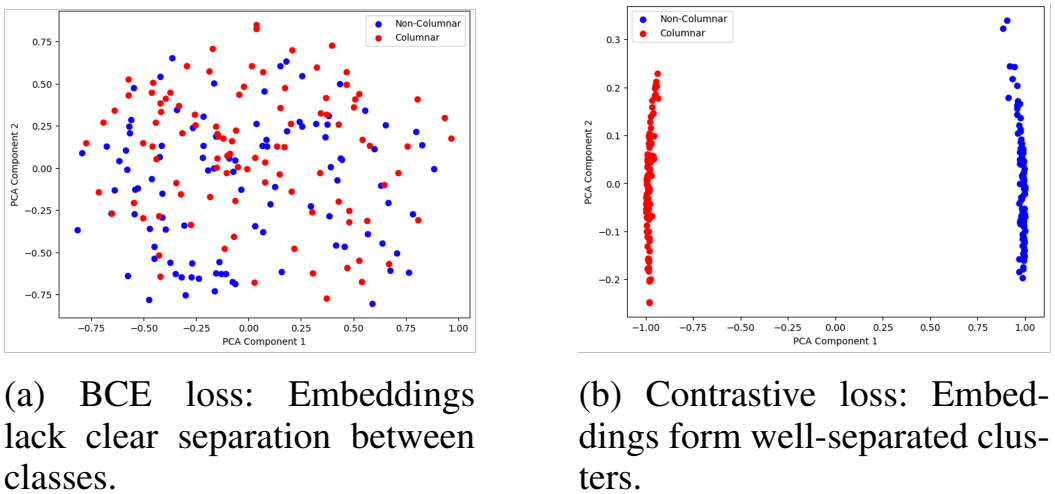
PCA visualization of patch embeddings learned with (a) binary cross-entropy (BCE) loss and (b) contrastive loss. BCE loss yields embeddings with minimal class separation, while contrastive loss produces compact and interpretable clusters. PCA is used to project high-dimensional embeddings into two dimensions.

In contrast, employing contrastive loss yields a well-structured latent space in which patches from each region form compact and clearly separated clusters (Figure 6b). The contrastive objective, driven by intra-class compactness (ℒ _intra_) and inter-class separation (ℒ_inter_), encourages the model to organize features such that similar patches are grouped together while different regions remain distinct.

These findings demonstrate that contrastive loss not only improves cluster formation in the embedding space, but also facilitates more reliable and interpretable patch-level classification for growth plate segmentation.

#### B. Impact of Embedding Dimensionality

We conducted an ablation study to assess how the dimensionality of the embedding space influences classification performance and interpretability. Specifically, we trained SPICE using various latent dimensions (e.g., 5, 10, 20, 30) while keeping all other components and training procedures fixed.

Our findings indicate that very low-dimensional embeddings (e.g., five dimensions or lower) are often insufficient to capture the nuanced morphological variations across chondrocyte zones, resulting in overlapping feature distributions and reduced classification accuracy. On the other hand, excessively high-dimensional embeddings (e.g., 20D or higher) tend to overfit the training data and yield less structured, harder-to-interpret latent spaces.

The 10-dimensional embedding space provided the best balance between discriminability and generalizability. It enabled compact clustering of patch representations corresponding to germinal, columnar, and hypertrophic zones, while maintaining strong performance on the unseen validation set. These results suggest that an appropriately constrained embedding dimensionality is essential for capturing biologically meaningful structure without compromising interpretability or robustness.

## VI. Discussion

In this study, we propose SPICE, a patch-wise segmentation framework that utilizes contrastive learning to enable accurate and annotation-efficient segmentation of growth plate histology. By integrating a contrastive learning–based embedding space with a lightweight classifier, our method effectively captures morphological distinctions among germinal, proliferative, and hypertrophic zones. Experimental results demonstrate that learning a structured latent space with contrastive loss leads to well-separated feature clusters and improved classification performance, with SPICE achieving an overall accuracy of 80% and F1-scores above 0.77 for all three zones.

A major advantage of our approach lies in its annotation efficiency. Unlike conventional pixel-level segmentation methods, which require dense, manually curated labels, SPICE relies only on a small number of representative patch-level annotations per zone. This significantly reduces labeling effort and facilitates generalization to unseen regions or samples with diverse histological characteristics.

Another key contribution is the use of a color-guided embedding model for ROI detection. Traditional RGB thresholding often fails to robustly extract the growth plate under varying staining conditions. In contrast, our embedding-driven ROI selection proves to be more flexible and adaptive, ensuring consistent patch extraction even in challenging images.

Moreover, by minimizing the requirement for dense pixel-wise annotations and instead relying on representative patch-level labels, our pipeline offers a path toward semi-automated annotation workflows. Once a small set of reference regions is provided by an expert, the system can automatically propagate labels across large histological datasets, significantly reducing manual workload and enabling scalable, high-throughput tissue analysis. This semi-automated approach could be further integrated into annotation tools, allowing experts to iteratively refine or correct predictions, thus streamlining the development of larger annotated datasets with minimal additional effort.

While our method performs well both quantitatively and qualitatively, it does have limitations. First, its accuracy depends on the quality and diversity of the training patches; inadequate representation of certain morphological variants may lead to misclassification. Second, the patch-wise framework, though modular, does not currently incorporate explicit modeling of spatial continuity between adjacent patches. Integrating spatial priors or graph-based post-processing could further refine segmentation boundaries.

Overall, SPICE provides a robust and interpretable framework for histological growth plate segmentation with minimal supervision. Its ability to generalize across staining variations, reduce annotation effort, and scale to large datasets makes it a valuable foundation for future research in skeletal development and osteoarthritis. Beyond growth plate analysis, this contrastive embedding-based strategy can be extended to other tissue types and modalities, offering a generalizable blueprint for lightweight, annotation-efficient biomedical image segmentation.

## VII. Future Work

A valuable future direction is to correlate segmented growth plate regions with biological or clinical phenotypes, such as osteoarthritis grade, cartilage thickness, or joint biomechanics. Such integration could enable the framework to serve as a biomarker discovery tool or to support quantitative histopathology workflows. Additionally, applying the method across developmental time points, disease models, or human cohorts would help validate its robustness and biological interpretability in varied contexts.

Exploring additional molecular markers for zone delineation offers a promising direction for enhancing spatial resolution and biological relevance. For instance, the incorporation of EDU signals—indicative of proliferative activity—can help distinguish hypertrophic and proliferative zones more accurately. Building on this, we are currently developing a multi-signal-based zone definition framework that integrates histological structure with molecular markers. This approach is expected to enrich morphometric and molecular analysis of the knee growth plate and cartilage, providing deeper insights into tissue organization and disease progression.

Overall, these future directions aim to expand the utility of our framework from local tissue characterization toward broader applications in developmental biology, disease modeling, and clinical diagnostics.

## References

[1] Ernst B Hunziker. Mechanism of longitudinal bone growth and its regulation by growth plate chondrocytes. Microscopy Research and Technique, 28(6):505–519, 1994.

[2] Joseph A Buckwalter and H John Mankin. Articular cartilage: tissue design and chondrocyte-matrix interactions. Instructional course lectures, 47:477–486, 1997.

[3] Olaf Ronneberger, Philipp Fischer, and Thomas Brox. U-net: Convolutional networks for biomedical image segmentation. CoRR, abs/1505.04597, 2015.

[4] Geert Litjens, Thijs Kooi, Babak Ehteshami Bejnordi, Arnaud Arindra Adiyoso Setio, Francesco Ciompi, Mohsen Ghafoorian, Jeroen A.W.M. van der Laak, Bram van Ginneken, and Clara I. Sánchez. A survey on deep learning in medical image analysis. Medical Image Analysis, 42:60–88, 2017.

[5] John R. Zech, Marcus A. Badgeley, Manway Liu, Anthony B. Costa, Joseph J. Titano, and Eric Karl Oermann. Variable generalization performance of a deep learning model to detect pneumonia in chest radiographs: A cross-sectional study. PLOS Medicine, 15(11):1–17, 11 2018.

[6] Nima Tajbakhsh, Liza Jeyaseelan, Qian Li, Jeffrey N Chiang, Ziyue Wu, and Xiaowei Ding. Guest editorial annotation-efficient deep learning: The holy grail of medical imaging. IEEE Transactions on Medical Imaging, 40(10):2526–2533, 2021.

[7] Karin Stacke, Gabriel Eilertsen, Jonas Unger, and Claes Lundström. Measuring domain shift for deep learning in histopathology. IEEE Journal of Biomedical and Health Informatics, 25(2):325–336, 2021.

[8] Ting Chen, Simon Kornblith, Mohammad Norouzi, and Geoffrey Hinton. A simple framework for contrastive learning of visual representations. In International Conference on Machine Learning (ICML), pages 1597–1607. PMLR, 2020.

[9] Ming Y. Lu, Drew F. K. Williamson, Tiffany Y. Chen, Richard J. Chen, Matteo Barbieri, and Faisal Mahmood. Data efficient and weakly supervised computational pathology on whole slide images, 2020.

[10] Raia Hadsell, Sumit Chopra, and Yann LeCun. Dimensionality reduction by learning an invariant mapping. In Proceedings of the IEEE Conference on Computer Vision and Pattern Recognition (CVPR), pages 1735–1742, 2006.

[11] Florian Schroff, Dmitry Kalenichenko, and James Philbin. Facenet: A unified embedding for face recognition and clustering. In Proceedings of the IEEE Conference on Computer Vision and Pattern Recognition (CVPR), pages 815–823, 2015.

[12] Yair Movshovitz-Attias, Alexander Toshev, Thomas K Leung, Sergey Ioffe, and Saurabh Singh. No fuss distance metric learning using proxies. In Proceedings of the IEEE International Conference on Computer Vision (ICCV), pages 360–368, 2017.

[13] Prannay Khosla, Patrick Teterwak, Chen Wang, Aaron Sarna, Yonglong Tian, Phillip Isola, Aaron Maschinot, Ce Liu, and Dilip Krishnan. Supervised contrastive learning. In Advances in Neural Information Processing Systems (NeurIPS), 2020.

[14] David Tellez, Geert Litjens, Péter Bándi, Wouter Bulten, Jasper Bokhorst, Francesco Ciompi, and Jeroen van der Laak. Quantifying the effects of data augmentation and stain color normalization in convolutional neural networks for computational pathology. Medical Image Analysis, 58:101544, 2019.

[15] Navid Koohbanani, Mostafa Jahanifar, and Nasir Rajpoot. Self-path: Self-supervision for classification of pathology images with limited annotations. IEEE Transactions on Medical Imaging, 40(10):2845–2856, 2021.

[16] Linjun Yang, Mitchell C Coleman, Madeline R Hines, Paige N Kluz, Marc J Brouillette, and Jessica E Goetz. Deep learning for chondrocyte identification in automated histological analysis of articular cartilage. Iowa Orthopaedic Journal, 39:1–8, 2019.

